# Ranking determinants of tolerance to central hypovolemia with a lumped-parameter model

**DOI:** 10.64898/2026.12.18.775224

**Authors:** Sara Hassan, Sherry Wang, Lizhi Wang, Guiping Hu

## Abstract

People differ substantially in tolerance to central hypovolemia, yet the contributions of circulating volume and baroreflex compensation remain difficult to separate because they covary. We quantified their influence in a lumped-parameter cardiovascular model and determined the scale of mechanism needed to reproduce differences between high- and low-tolerance humans. We simulated a 512-subject virtual population in a three-compartment model with beat-level sympathetic baroreflex control and varied thirteen subject properties independently across an 8,192-point Sobol design to rank determinants of the cumulative stress index (CSI): lower-body negative pressure tolerated before systolic pressure stayed below 80 mmHg for five consecutive beats. Under independent sampling, blood volume and unstressed venous volume had a group total-order Sobol index 11.48 times that of the eight modeled sympathetic baroreflex parameters (95% CI: 11.00–12.03), holding across all nine sampling-range combinations (ratio 2.44–31.85). However, this hierarchy depends on between-subject variation in resting stressed volume: when extra blood was assigned to the unstressed reservoir, volume state led for mismatches of *±*20% or more of nominal (1,200 mL), whereas sympathetic reflexes led at *±*10% or less. Chronotropic gain had negligible influence (total-order index, 0.004). Raising chronotropic reserve to the measured high-tolerance value increased heart rate by 21.9% but cut stroke volume by 15.3%, raising cardiac output by only 3.3% because venous-return limitation made additional beats smaller rather than more productive. At measured human values, combined reserve differences were worth 55 mL of circulating volume, far below the 434 mL minimum needed for the 2.23-fold human tolerance contrast. Volume state dominates modeled tolerance when effective stressed volume varies substantially across individuals, and venous-return limitation bounds reflex reserve, motivating direct measurement of circulating volume alongside tolerance.

**Author summary:** People differ several-fold in how much blood loss they can tolerate before their circulation begins to fail, yet separating the causes is difficult. Two explanations compete: some individuals may carry more effective circulating blood volume, whereas others may have stronger reflexes that constrict vessels and accelerate the heart. Because these traits covary in living people, measurements alone cannot isolate them. We used a computer model of the circulation to vary volume and reflex properties independently and compare their influence.

When blood volume and vascular capacity varied independently, volume state mattered far more than reflex strength across every range combination tested. When extra blood was instead matched to a larger venous reservoir, the ranking shifted: volume led when resting effective volume varied by 20% or more between people, whereas sympathetic reflexes led when it varied by 10% or less.

Finally, we tested whether measured reflex differences between high- and low-tolerance volunteers could explain their tolerance gap. In the model, those differences were worth about 55 milliliters of blood—far short of the 434 milliliters or more required—because limited blood return to the heart prevents faster beating from raising cardiac output.

## Introduction

Hemorrhage remains a leading cause of preventable death after traumatic injury, and survival depends in part on how effectively the cardiovascular system compensates for falling central blood volume before arterial pressure collapses [1]. This compensatory capacity varies markedly across individuals. Under lower-body negative pressure (LBNP), a standard experimental method for inducing graded central hypovolemia, roughly one quarter to one third of healthy adults exhibit low tolerance [2, 3]. In a cohort of 172 healthy volunteers, presyncope occurred at 971 *±* 25 s in low-tolerance subjects compared with 1,545 *±* 23 s in high-tolerance subjects [4], a 1.59-fold contrast in endurance time. Because suction deepens in stages, later intervals contribute disproportionately to cumulative orthostatic load, yielding an estimated 2.23-fold difference in the cumulative stress index (CSI; Simulated LBNP protocol).

This inter-individual variability has direct clinical consequences. Autonomic compensation maintains arterial pressure near baseline until physiological reserve is nearly exhausted, after which decompensation can occur abruptly [1]. Triage thresholds anchored to population averages therefore risk under-treating low-tolerance patients and over-treating high-tolerance ones; indeed, clinical hemorrhage staging schemes built on averaged vital-sign responses successfully classify only about 9% of trauma patients [5].

Heart rate, peripheral vascular resistance, and sympathetic nerve activity have all been investigated as candidate determinants of tolerance, yet their mechanistic roles remain unsettled. Low- and high-tolerance individuals recruit heart-rate and vascular-resistance responses at similar rates during progressive hypovolemia [1], and neither resting muscle sympathetic nerve activity nor resting sympathetic baroreflex sensitivity separates the two groups [2]. An influential alternative hypothesis is that tolerance depends less on reflex sensitivity than on physiological reserve—the ceiling to which heart rate, contractility, or vascular resistance can be driven before exhaustion [6].

Testing this reserve hypothesis directly in living humans is difficult. Unstressed venous volume cannot be measured directly in vivo, circulating blood volume is rarely reported alongside LBNP tolerance in the human cohorts used to define tolerance groups, and key physiological properties covary: total blood volume scales with body size and aerobic fitness, while vascular tone and cardiac contractility share central autonomic control. Mechanistic cardiovascular models offer a way to disentangle these factors by varying each property independently. However, model-based rankings carry two well-known vulnerabilities: global sensitivity indices depend heavily on the parameter ranges and coupling assumptions chosen by the modeler, and parameter importance within a simulation does not by itself establish whether a model can reproduce observed human tolerance contrasts.

Prior modeling studies provide important context but leave both questions open. An integrative physiology model validated against human LBNP measurements [7] was later applied to hemorrhage in a sampled virtual population, identifying stressed blood volume as the sole significant predictor of circulatory collapse [8]. A recent sex-specific lumped-parameter LBNP model calibrated to male and female averages stops at −40 mmHg, well short of presyncope [9]. Most closely related to our work, Ursino’s classical sensitivity analysis halved individual baroreflex effector gains during a fixed 20% hemorrhage in a single reference subject, finding venous unstressed-volume control dominant and heart-rate control negligible [10]; however, that study examined steady-state responses at one operating point rather than tolerance across a staged protocol and did not distinguish total blood volume from unstressed venous volume. More broadly, global sensitivity analyses of cardiovascular models routinely fix parameter sampling ranges in advance without testing how range width or volume–capacity coupling alters the resulting hierarchy [11–13].

Here, we address these gaps using a closed-loop lumped-parameter cardiovascular model with a beat-level arterial baroreflex regulating four sympathetic effectors: ventricular contractility, systemic vascular resistance, heart rate, and venous unstressed volume [14, 15]. Two of the model’s 29 fixed parameters were fitted so that heart-rate progression during graded hemorrhage falls within Advanced Trauma Life Support (ATLS) staging bands, used strictly as a nominal calibration target rather than clinical ground truth. We generated a 512-subject virtual population by sampling 13 subject properties across a staged LBNP protocol, quantified parameter influence using direct group total-order Sobol indices [16] on a separate 8,192-point design, tested robustness across sampling-range widths, volume–capacity coupling regimes, pooling variability, protocol censoring, and controller dynamics, and evaluated whether measured human baroreflex reserve differences can account for the observed human tolerance gap.

This study makes three primary contributions:

- **A quantitative regime boundary for tolerance determinants**. Under independent sampling, blood volume and unstressed venous volume together carry a direct group total-order Sobol index 11.48 times that of the eight modeled sympathetic baroreflex parameters (95% CI: 11.00–12.03; *N* = 8,192), and this ordering holds across all nine sampling-range combinations (ratio 2.44–31.85), per-subject pooling variability, extended uncensored protocols, and oscillation-free controller dynamics. Crucially, however, coupling blood volume to unstressed venous capacity reveals that volume dominance depends on between-subject variation in resting stressed volume: volume state leads when resting stressed-volume mismatch reaches *±*20% or more of nominal (1,200 mL), whereas sympathetic reflexes lead at *±*10% or less, placing the crossover near *±*15%.
- **A common-currency test against human reserve data**. Rather than reporting sensitivity rankings alone, we evaluate the hemodynamic effect of measured chronotropic and vasoconstrictor reserve differences between high- and low-tolerance humans [4]. In the model, both reserve differences combined are equivalent to only 55 mL of circulating blood volume (66 mL under oscillation-free relaxation), against at least 434 mL of effective preload needed to reproduce the 2.23-fold human tolerance contrast. Near decompensation, the modeled circulation is limited by venous return, so raising heart rate divides a nearly fixed venous inflow into smaller beats rather than increasing cardiac output.
- **A reusable, vectorized computational platform**. We provide a double-precision JAX implementation that simulates a 512-subject, 900-beat LBNP protocol in approximately two minutes on a standard CPU, together with every experiment script and saved output needed to reproduce and extend all reported analyses.

## Materials and methods

### Model formulation

We modeled the systemic circulation as a closed-loop, lumped-parameter (0D) network comprising three compartments: the left ventricle, systemic arteries, and systemic veins. A beat-level arterial baroreflex regulated four sympathetic effectors: ventricular contractility, systemic vascular resistance, heart rate, and venous unstressed volume. Throughout, pressure, volume, flow, and time are expressed in mmHg, mL, mL · s^−1^, and seconds, respectively.

Left ventricular pressure followed a time-varying elastance formulation [17] coupled to an exponential end-diastolic pressure–volume relation (EDPVR):

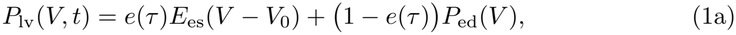

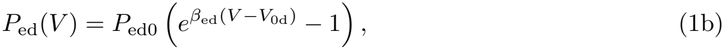

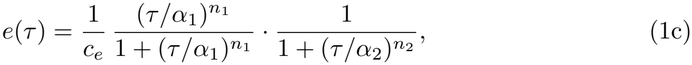

where *τ* = *t/T* ∈ [0, 1] is the normalized cardiac-cycle phase for cycle length *T*, and *e*(*τ* ) ∈ [0, 1] is the normalized double-Hill ventricular activation function [18, 19] with constants *α*_1_ = 0.303, *n*_1_ = 1.32, *α*_2_ = 0.508, *n*_2_ = 21.9, and normalization factor *c*_*e*_ = 0.5980 chosen so that max_*τ*∈[0,1]_ *e*(*τ* ) = 1. Baseline ventricular parameters were *E*_es_ = 2.5 mmHg · mL^−1^, *V*_0_ = *V*_0d_ = 10 mL, *P*_ed0_ = 0.35 mmHg, and *β*_ed_ = 0.027 mL^−1^. Using an exponential EDPVR captures progressive chamber stiffening at higher volumes rather than imposing preload limitation by construction. Because activation is parameterized over normalized phase *τ*, systolic and diastolic durations scale proportionally with *T* ; the physiological implications of this simplification compared with heart-rate-dependent systolic duration [10, 20] are examined in the Discussion.

Mitral and aortic valves were modeled as ideal diodes with constant forward resistances:

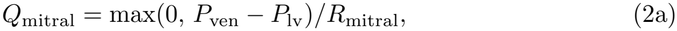

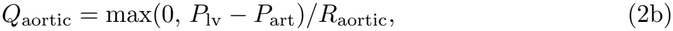

with *R*_mitral_ = 0.005 and *R*_aortic_ = 0.006 mmHg · s · mL^−1^, and without a force–velocity ejection correction.

Systemic arterial and venous pressures obeyed linear compliance relations:

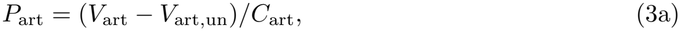

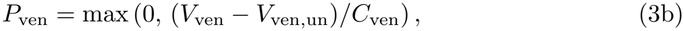

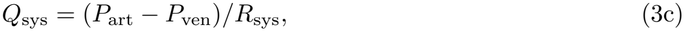

where *V*_art,un_ = 700 mL, *V*_ven,un_ = 2,400 mL, *C*_art_ = 1.5 mL · mmHg^−1^, *C*_ven_ = 150 mL · mmHg^−1^, and *R*_sys_ = 1.0 mmHg · s · mL^−1^. Only stressed volume (total compartment volume minus unstressed volume) generates distending pressure; thus *V*_ven,un_ represents the venous capacitance reservoir available for sympathetic recruitment and susceptible to LBNP-induced sequestration.

Volume conservation across the three compartments is governed by

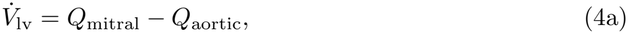

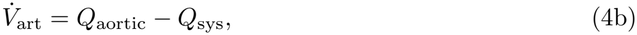

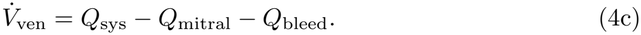

The hemorrhage flow *Q*_bleed_ was active only during graded hemorrhage calibration and was zero during all LBNP simulations. Venous pressure was floored at zero to represent venous collapse; removing this floor did not alter CSI for any of 256 tested subjects (S1 Text §S4).

The arterial baroreflex followed the Ursino–Heldt modeling lineage [10, 15]. At the end of each cardiac cycle, beat-mean arterial pressure (MAP) was compared against a reference set-point *P*_ref_ to compute the normalized pressure error *ε*. For each effector *X* ∈ *{*ino, vaso, chrono, veno*}*, normalized sympathetic effort *s*_*X*_ and effector scaling command *f*_*X*_ were defined as

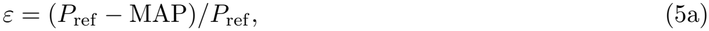

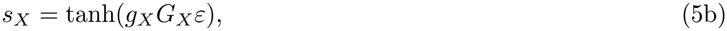

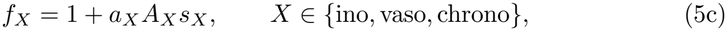

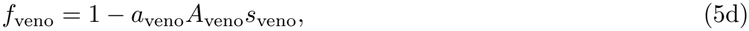

where *G*_*X*_ and *A*_*X*_ denote the nominal gain and reserve amplitude (Table 1), and *g*_*X*_ and *a*_*X*_ denote dimensionless per-subject multipliers (unity in the baseline model; Table 2). The opposite sign on *f*_veno_ ensures that falling arterial pressure reduces unstressed venous volume, mobilizing blood into the stressed compartment. Because tanh(·) ∈ (−1, 1), the effective gain *g*_*X*_ *G*_*X*_ governs the slope of recruitment around *P*_ref_, while the effective reserve *a*_*X*_ *A*_*X*_ sets the asymptotic ceiling 1 *± a*_*X*_ *A*_*X*_ independently of gain.

**Table 1.**
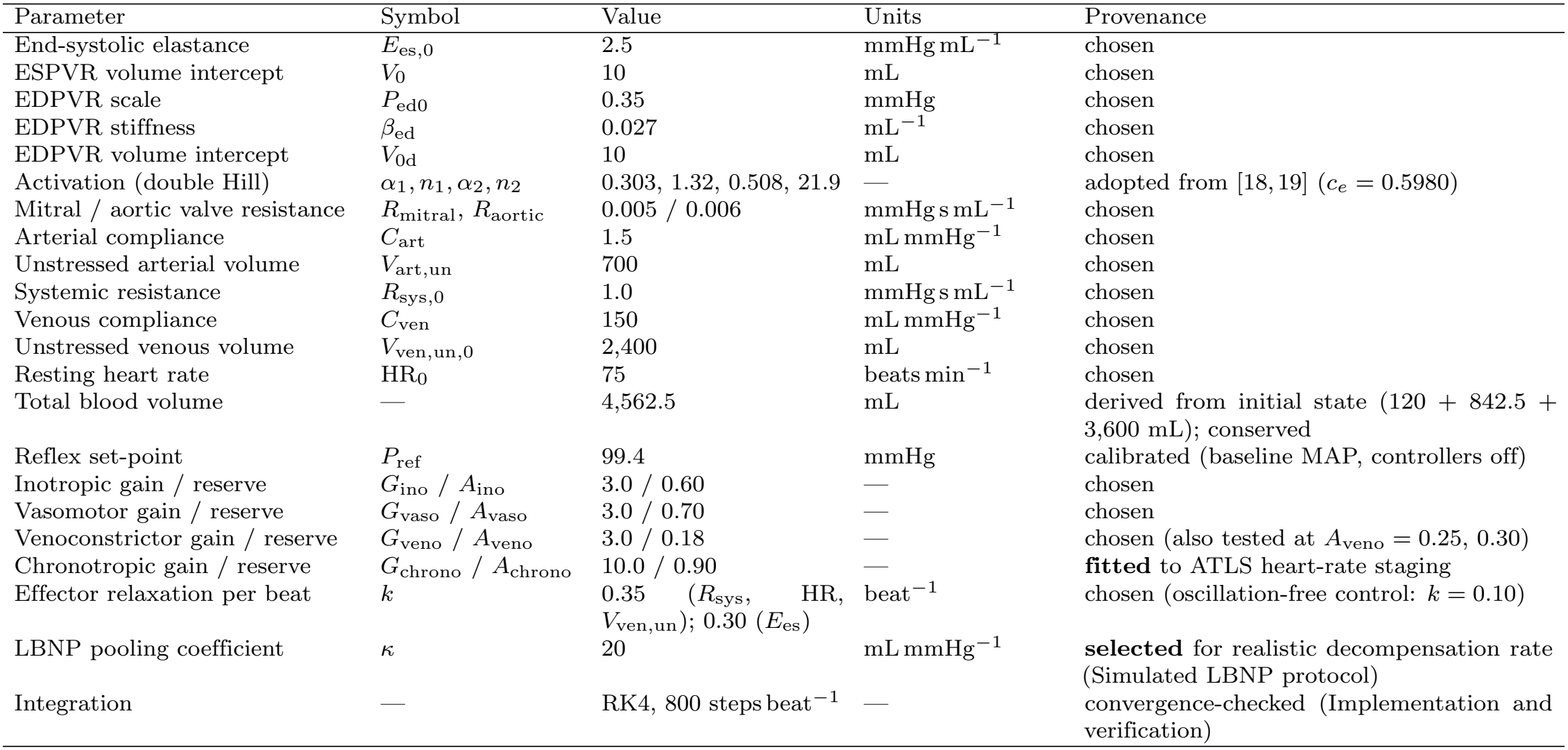
Baseline parameter values and provenance. *Chosen* indicates values selected so that the nominal model achieves an accepted physiological resting state rather than fitted to independent parameter measurements; *fitted* indicates adjustment to an external target; *calibrated* indicates computation from the model’s own baseline.

| Parameter | Symbol | Value | Units | Provenance |
|---|---|---|---|---|
| End-systolic elastance | *E*<sub>es,0</sub> | 2.5 | mmHg mL<sup>−1</sup> | chosen |
| ESPVR volume intercept | *V*<sub>0</sub> | 10 | mL | chosen |
| EDPVR scale | *P*<sub>ed0</sub> | 0.35 | mmHg | chosen |
| EDPVR stiffness | *β*<sub>ed</sub> | 0.027 | mL<sup>−1</sup> | chosen |
| EDPVR volume intercept | *V*<sub>0d</sub> | 10 | mL | chosen |
| Activation (double Hill) | *α*<sub>1</sub>, *n*<sub>1</sub>, *α*<sub>2</sub>, *n*<sub>2</sub> | 0.303, 1.32, 0.508, 21.9 | — | adopted from [18, 19] (*c*<sub>*e*</sub> = 0.5980) |
| Mitral / aortic valve resistance | *R*<sub>mitral</sub>, *R*<sub>aortic</sub> | 0.005 / 0.006 | mmHg s mL<sup>−1</sup> | chosen |
| Arterial compliance | *C*<sub>art</sub> | 1.5 | mL mmHg<sup>−1</sup> | chosen |
| Unstressed arterial volume | *V*<sub>art,un</sub> | 700 | mL | chosen |
| Systemic resistance | *R*<sub>sys,0</sub> | 1.0 | mmHg s mL<sup>−1</sup> | chosen |
| Venous compliance | *C*<sub>ven</sub> | 150 | mL mmHg<sup>−1</sup> | chosen |
| Unstressed venous volume | *V*<sub>ven,un,0</sub> | 2,400 | mL | chosen |
| Resting heart rate | HR<sub>0</sub> | 75 | beats min<sup>−1</sup> | chosen |
| Total blood volume | — | 4,562.5 | mL | derived from initial state (120 + 842.5 + 3,600 mL); conserved |
| Reflex set-point | *P*<sub>ref</sub> | 99.4 | mmHg | calibrated (baseline MAP, controllers off) |
| Inotropic gain / reserve | *G*<sub>ino</sub> / *A*<sub>ino</sub> | 3.0 / 0.60 | — | chosen |
| Vasomotor gain / reserve | *G*<sub>vaso</sub> / *A*<sub>vaso</sub> | 3.0 / 0.70 | — | chosen |
| Venoconstrictor gain / reserve | *G*<sub>veno</sub> / *A*<sub>veno</sub> | 3.0 / 0.18 | — | chosen (also tested at *A*<sub>veno</sub> = 0.25, 0.30) |
| Chronotropic gain / reserve | *G*<sub>chrono</sub> / *A*<sub>chrono</sub> | 10.0 / 0.90 | — | **fitted** to ATLS heart-rate staging |
| Effector relaxation per beat | *k* | 0.35 (*R*<sub>sys</sub>, HR, *V*<sub>ven,un</sub>); 0.30 (*E*<sub>es</sub>) | beat<sup>−1</sup> | chosen (oscillation-free control: *k* = 0.10) |
| LBNP pooling coefficient | *κ* | 20 | mL mmHg<sup>−1</sup> | **selected** for realistic decompensation rate (Simulated LBNP protocol) |
| Integration | — | RK4, 800 steps beat<sup>−1</sup> | — | convergence-checked (Implementation and verification) |

**Table 2.**
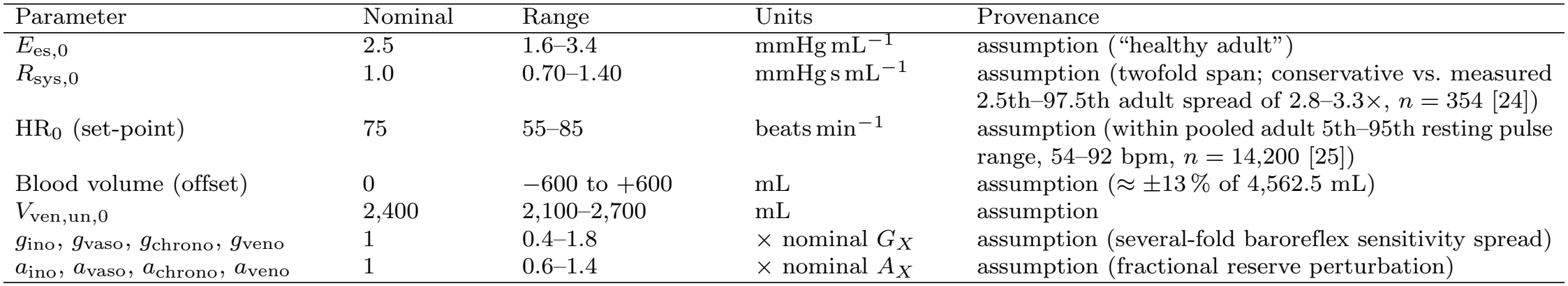
Sampling ranges for the thirteen varied subject properties. Sampling was uniform within each interval. Here *g*_*X*_ and *a*_*X*_ are dimensionless per-subject multipliers applied to nominal *G*_*X*_ and *A*_*X*_ in Table 1.

| Parameter | Nominal | Range | Units | Provenance |
|---|---|---|---|---|
| *E*<sub>es,0</sub> | 2.5 | 1.6–3.4 | mmHg mL<sup>−1</sup> | assumption (“healthy adult”) |
| *R*<sub>sys,0</sub> | 1.0 | 0.70–1.40 | mmHg s mL<sup>−1</sup> | assumption (twofold span; conservative vs. measured 2.5th–97.5th adult spread of 2.8–3.3×, *n* = 354 [24]) |
| HR<sub>0</sub> (set-point) | 75 | 55–85 | beats min<sup>−1</sup> | assumption (within pooled adult 5th–95th resting pulse range, 54–92 bpm, *n* = 14,200 [25]) |
| Blood volume (offset) | 0 | −600 to +600 | mL | assumption (≈ ±13 % of 4,562.5 mL) |
| *V*<sub>ven,un,0</sub> | 2,400 | 2,100–2,700 | mL | assumption |
| *g*<sub>ino</sub>, *g*<sub>vaso</sub>, *g*<sub>chrono</sub>, *g*<sub>veno</sub> | 1 | 0.4–1.8 | × nominal *G*<sub>*X*</sub> | assumption (several-fold baroreflex sensitivity spread) |
| *a*<sub>ino</sub>, *a*<sub>vaso</sub>, *a*<sub>chrono</sub>, *a*<sub>veno</sub> | 1 | 0.6–1.4 | × nominal *A*<sub>*X*</sub> | assumption (fractional reserve perturbation) |

The four commands scaled the beat-level effector targets:

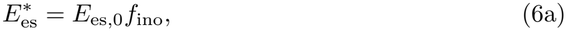

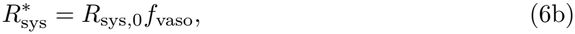

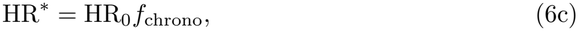

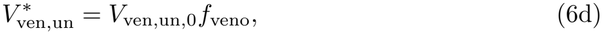

with cycle duration *T* = 60*/*HR. Each controlled variable relaxed exponentially toward its target once per beat:

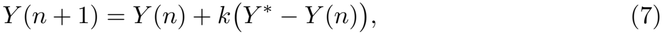

using *k* = 0.35 for *R*_sys_, HR, and *V*_ven,un_, and *k* = 0.30 for *E*_es_ in the primary configuration, plus an oscillation-free slower relaxation (*k* = 0.10) evaluated in robustness testing. End-systolic elastance was clipped to [0.5, 6.0] mmHg · mL^−1^, bracketing the clinical resting range of [21]; no virtual subject reached this ceiling (maximum observed value, 5.30 mmHg · mL^−1^; S1 Text §S4).

Five structural features of this formulation shape how the results should be interpreted: (i) the exponential EDPVR avoids artificial preload limitation; (ii) the baroreflex includes neither explicit transport delays nor a vagal cardiac pathway, so chronotropic findings pertain strictly to the sympathetic effector and discrete one-beat feedback can induce resting limit cycles at high loop gain; (iii) because every effector command is a monotone function of pressure error, sympathetic withdrawal and vasovagal bradycardia are excluded; (iv) the single lumped venous compartment omits parallel splanchnic and extrasplanchnic beds and therefore excludes flow-redistribution augmentation of venous return (the DeJager–Krogh mechanism); and (v) the pulmonary circulation is omitted, excluding pulmonary blood volume from recruitment. Each feature is addressed explicitly in the Discussion.

### Calibration

The nominal reflex set-point was calibrated to *P*_ref_ = 99.4 mmHg, the exact steady-state MAP of the baseline model with baroreflex control disabled (S1 Text §S4). In the primary analysis all virtual subjects shared this set-point, meaning that subjects whose uncontrolled baseline MAP differed from 99.4 mmHg entered LBNP with the reflex partially engaged. To ensure that this choice did not inflate volume dominance, we repeated both the primary Sobol decomposition and the full nine-cell sampling-range grid with each subject assigned its own controllers-off baseline MAP as *P*_ref_ (Robustness to chronotropic dynamics, resting oscillations, and reference pressure; S1 Text §S7).

Of the model’s 29 fixed parameter values (Table 1), two chronotropic parameters (*G*_chrono_ and *A*_chrono_) were fitted to heart-rate progression across ATLS hemorrhage classes, one (*P*_ref_ ) was calibrated from the nominal baseline, four ventricular activation constants were adopted from prior literature [18, 19], one (*κ*) was selected to yield a decompensation rate consistent with human LBNP protocols, and the remaining 21 were chosen so that the nominal resting circulation lands inside accepted physiological ranges rather than fitted to individual experimental recordings.

Graded hemorrhage calibration removed 0 to 45% of blood volume in 5% increments over a 60-beat bleed window, with the baroreflex both intact and disabled (Baseline behavior and population tolerance; S1 Text §S6). Although ATLS staging classifies only about 9% of trauma patients when all four clinical signs are required simultaneously [5], its heart-rate bands provide an established nominal reference for tachycardia progression across graded blood loss and serve here solely as a calibration target for the nominal chronotropic controller rather than as independent validation or clinical ground truth.

Importantly, fitting the nominal reserve amplitude *A*_chrono_ does not bias our later comparison against measured human reserve values (Contribution of measured baroreflex reserve): each matched virtual subject’s multiplier *a*_*X*_ is defined as the measured human reserve fraction divided by *A*_*X*_, so *A*_*X*_ cancels identically and the effective ceiling equals the measured human fraction (S1 Text §S1). Because the 13 sensitivity parameters were sampled independently across assigned intervals rather than estimated from individual recordings, practical parameter identifiability [11] does not constrain the variance decomposition; instead, the ranking depends on the sampling ranges and coupling structure, which we probe directly.

### Simulated LBNP protocol

During LBNP simulations total blood volume was conserved (*Q*_bleed_ = 0), and lower-body suction was represented as an increase in effective unstressed venous volume:

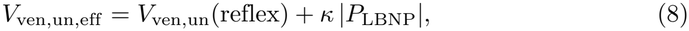

where *V*_ven,un,eff_ substitutes for *V*_ven,un_ in Eq (3b) while the baroreflex reference *V*_ven,un,0_ in Eq (6d) remains unchanged. With nominal *κ* = 20 mL · mmHg^−1^, suction at −60 mmHg sequesters 1,200 mL into the unstressed venous reservoir.

This formulation treats suction-induced pooling as instantaneous within the beat in which LBNP changes, without a separate lower-body compartment or redistribution time constant. Consequently, subjects typically reach the pressure threshold one to two beats after a stage transition, limiting the stepwise endpoint to 19 discrete values and placing redistribution kinetics outside the scope of the model. A continuous equal-stress ramp addresses the discretization of the endpoint, though not pooling kinetics.

Published estimates of human pooling per mmHg of suction vary up to 3.5-fold: adult lower-body sequestration at −60 mmHg spans roughly 1,000–1,500 mL [22] (16.7–25 mL · mmHg^−1^), whereas the compartmental transfer in [15] implies 7.1 mL · mmHg^−1^. We selected *κ* = 20 mL · mmHg^−1^ to produce a decompensation fraction consistent with human LBNP protocols; at 7.1 mL · mmHg^−1^ only 10 of 512 subjects in the sweep design decompensated (vs. 438 of 512 at 20 mL · mmHg^−1^). We tested both a six-value sweep of fixed *κ* (excluding settings where greater than 75% of subjects completed the protocol, pre-specified before inspection; S1 Text §S3, Fig S3) and a 14-parameter Sobol design in which *κ* itself varied across subjects over 16.7–25 mL · mmHg^−1^ (Sensitivity to sampling ranges, volume–capacity coupling, and protocol structure). Across the four informative fixed settings (13.5–25 mL · mmHg^−1^), the volume-to-reflex ratio remained strongly above parity (Λ = 7.53 [6.10, 9.36], 12.13 [10.01, 14.82], 12.28 [10.31, 14.78], and 9.68 [8.10, 11.60]).

Each primary simulation comprised 40 warm-up beats and 60 baseline beats at 0 mmHg, followed by eight 100-beat stages stepping in 10-mmHg increments from −20 to −90 mmHg (stages starting at post-warm-up beats 60, 160, …, 760). To quantify right-censoring at the −90 mmHg ceiling, we also ran an extended 14-stage protocol stepping to −150 mmHg (1,460 post-warm-up beats), in which zero subjects completed the protocol. In addition, we ran a continuous ramp falling at 0.1 mmHg per beat from −15 mmHg at beat 60 (reaching −95 mmHg at beat 860), matched to the stepwise protocol’s cumulative stress within 0.1% overall (within 0.25% at every stage boundary) and matching each stage’s mean suction within 0.05 mmHg.

For scoring, each 100-beat stage was assigned a duration of *T* = 3 min independent of heart rate. Because stages run for 100 simulated beats while CSI credits a fixed 3 min per stage, tachycardic subjects spend less physical time per stage than bradycardic subjects. In the present model this does not alter stage-end hemodynamics because pooling has no time constant and MAP settles rapidly (stage-end MAP differed from MAP 30 beats earlier by a median of 0.000 mmHg among steady subjects; S1 Text §S8); however, the distinction would matter in extensions incorporating time-dependent pooling kinetics or transcapillary filtration. Because human comparison protocols vary in suction steps and stage durations (1–9 min) [2, 4, 22] and absolute CSI scales linearly with *T*, all model-to-human comparisons use dimensionless CSI ratios or are recomputed directly on the U.S. Army Institute of Surgical Research (USAISR) stage schedule (S1 Text §S3).

Following [3], decompensation was defined as systolic arterial pressure (peak pressure per beat) falling below 80 mmHg for five consecutive beats, assigned to the first beat of the sequence. Similar 80 mmHg criteria appear in [2, 6], whereas [7] uses 70 mmHg within a compound threshold. Tolerance was quantified via the cumulative stress index [23]:

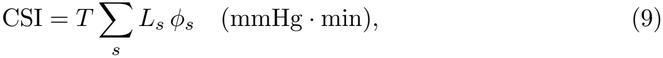

where *L*_*s*_ is the suction magnitude of stage *s* (mmHg) and *ϕ*_*s*_ ∈ [0, 1] is the fraction of stage *s* completed prior to decompensation. Baseline beats received zero credit, and subjects completing all stages received the maximum protocol score. Under the stepwise schedule, 99.6% of decompensating subjects reached the criterion within three beats of a stage transition (78% exactly one beat into a stage), yielding 19 distinct CSI values. Raw decompensation beat (with completers encoded at the protocol end) and maximum suction withstood were analyzed as alternative encodings of the same endpoint.

### Virtual population and sensitivity analysis

We generated a 512-subject *virtual population* via Latin-hypercube sampling of 13 subject properties independently over uniform intervals (Table 2): end-systolic elastance, systemic vascular resistance, resting heart rate, total blood volume offset ( *±*600 mL around 4,562.5 mL), unstressed venous volume (2,100–2,700 mL), and the per-subject gain (*g*_*X*_, 0.4–1.8) and reserve (*a*_*X*_, 0.6–1.4) multipliers of all four baroreflex effectors.

Two of the thirteen ranges were cross-checked against adult reference populations: resting heart rate (55–85 bpm) sits within the 5th–95th percentile of adult resting pulse (54–92 bpm, *n* = 14,200 [25]), and the twofold systemic-resistance range is conservative relative to the 2.8–3.3 *×* 2.5th–97.5th percentile spread measured in 354 healthy adults [24]. The remaining eleven intervals are modeling assumptions rather than empirical distributions. We therefore tested structural and distributional sensitivity along six axes:

1. **Joint sampling-range grid:** a 3 *×* 3 grid combining blood-volume half-widths of *±*300, *±*600, and *±*900 mL with reserve-multiplier intervals of 0.8–1.25, 0.6–1.4, and 0.4–1.8 (gains fixed at 0.4–1.8), evaluated under both shared and per-subject *P*_ref_ .
2. **Volume–capacity coupling:** because independent sampling routes the full *±*600 mL blood-volume spread directly into resting stressed volume, we tested (a) *proportional coupling*, where unstressed venous volume increases by (2,400*/*4,562.5) Δ*BV* alongside its sampled variation, and (b) *full coupling*, where *V*_ven,un_ = 2,400 + Δ*BV* + *m* so all extra blood enters the unstressed reservoir and subjects differ only by a stressed-volume mismatch *m* spanning *±*5% to *±*50% of the nominal 1,200 mL venous stressed volume ( *±*60 to *±*600 mL), both with standard venoconstriction and with recruitable venoconstrictor volume pinned to *A*_veno_ *a*_veno_ *×* 2,400 mL.
3. **Per-subject pooling variability:** adding *κ* sampled uniformly over 16.7–25 mL·mmHg^−1^ [22] as a 14th property in its own group.
4. **Venoconstrictor ceiling:** increasing nominal *A*_veno_ from 0.18 (432 mL) to 0.25 (600 mL) and 0.30 (720 mL), spanning published physiological splanchnic and systemic venoconstrictor mobilization estimates [26, 27].
5. **Controller dynamics and oscillations:** reducing per-beat relaxation to *k* = 0.10 (which eliminates all resting limit cycles while preserving ATLS calibration), alongside *G*_chrono_*/*4 and complete chronotropic ablation.
6. **Protocol and outcome variants:** the extended −150 mmHg uncensored protocol, the continuous equal-stress ramp, fixed *V*_ven,un_, and maximum suction as the outcome.

Subjects were retained in the primary analysis regardless of resting oscillation status. Resting limit cycles—defined as peak-to-peak MAP variation exceeding 1 mmHg over the final 20 baseline beats—occurred in 151 of 512 subjects (29.5%) and persisted across integration step counts from 200 to 3,200 steps per beat (S1 Text §S8). These cycles are an artifact of the discrete one-beat feedback update at high chronotropic loop gain and vanish completely when *k* = 0.10 or when chronotropic control is disabled. Note also that our deterministic experiments use two distinct reference parameterizations: baseline, hemorrhage, and direct volume-sweep checks use the Table 1 values, whereas all matched-pair reserve comparisons set non-varied properties to the midpoints of Table 2 (*g*_*X*_ = 1.1, HR_0_ = 70 bpm, *R*_sys,0_ = 1.05 mmHg · s · mL^−1^; S1 Text §S10).

Variance-based Sobol indices were estimated via a Saltelli sampling design [16] and Jansen’s total-order estimator [28]. From independent base matrices ***A*** and ***B***, column-swapped matrices ***AB***_*i*_ yielded individual indices in *N* (*d* + 2) evaluations (122,880 at *N* = 8,192; 7,680 at *N* = 512 for *d* = 13), and three group-swapped matrices ***AB***_*G*_ reused base outputs (147,456 and 9,216 total evaluations, respectively). Group-only robustness designs required 5*N* = 2,560 evaluations at *N* = 512. These *sensitivity designs* were drawn independently from the 512-subject virtual population (fixed seeds: 42 for the virtual population, 7 for sensitivity designs, 1 for bootstraps).

The individual total-order index was computed as

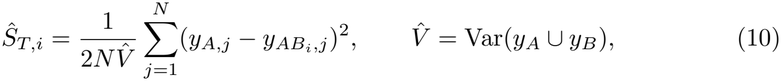

using population variance (no Bessel correction) over pooled base outputs. Total-order indices capture both main effects and all higher-order interactions. To rank parameter families without double-counting internal interactions, we partitioned the 13 inputs into three groups—volume state (blood volume and *V*_ven,un_), sympathetic baroreflex (all four gains and four reserves), and other subject properties (*E*_es,0_, *R*_sys,0_, HR_0_)—and evaluated group total-order indices directly via

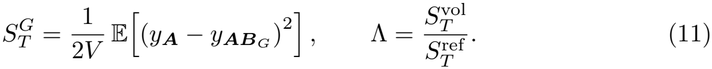

A ratio Λ *>* 1 indicates that volume state accounts for a larger total-order share of tolerance variance than the eight baroreflex parameters combined. Because summing individual *S*_*T,i*_ within a group counts pairwise internal interactions twice, the true group index cannot exceed the member sum; at finite *N* separate estimators need not obey this bound strictly, so we track it as a convergence diagnostic. At *N* = 8,192 the inequality holds for every group (0.938 *<* 0.973 for volume state; 0.082 *<* 0.136 for the reflex group), and it holds across every *N* from 1,024 to 8,192 (S1 Text §S11). Because the venoconstrictor effector acts on *V*_ven,un_, we verified that holding *V*_ven,un_ fixed or pinning venoconstrictor recruitable volume does not alter the ranking (S1 Text §S12).

Headline indices are reported at *N* = 8,192, while every robustness design—including both nine-cell range grids—is reported uniformly at *N* = 512. At the default setting, the *N* = 512 group ratio (12.28, 95% CI [10.31, 14.78]) comfortably brackets the *N* = 8,192 headline (11.48, [11.00, 12.03]). All 95% confidence intervals for 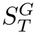 and Λ were obtained by joint bootstrap resampling of subject rows across ***A, B, AB***_*i*_, and ***AB***_*G*_ (*B* = 2,000 replicates; 2.5th–97.5th percentiles), preserving cross-group covariance; no replicate triggered the 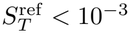 stability guard.

### Implementation and verification

The model was implemented in Python 3.12.3 with JAX 0.11.0 (jaxlib 0.11.0) in double precision, NumPy 2.5.2 and SciPy 1.18.0; figures were drawn with Matplotlib 3.11.1. Integration used a fixed-step fourth-order Runge–Kutta scheme with 800 steps per cardiac cycle, preserving static array shapes across changing heart rates. Just-in-time compilation and vectorized execution allowed the 512-subject, 900-beat protocol to run in about two minutes (110 s including compilation) in a single process on an Intel Core Ultra 7 255H processor (16 cores, 7.6 GB RAM; Ubuntu 24.04 under Windows Subsystem for Linux 2).

Blood volume was conserved to within 1.5 *×* 10^−9^ mL over 500 beats. Although non-smooth ideal-diode valves reduced pointwise stroke-volume convergence to first–second order, scored LBNP outcomes were invariant under step refinement: zero of 128 subjects changed decompensation beat or CSI across 400, 800, 1,600, and 3,200 steps per beat (with *P*_ref_ recalibrated at each step count). The Sobol estimator recovered analytic Ishigami total-order indices to within 0.009 at *N* = 8,192 (S1 Text §S4). All code, experiment scripts, saved outputs and software environment details are supplied in S2 File, reported in accordance with cardiovascular mechanistic modeling guidelines [29].

### Human reference data, sex, and ethics

Human reserve and tolerance benchmarks come from a published cohort of 172 healthy, normotensive, nonsmoking adults (74 women, 98 men): 59 low-tolerance subjects (32 women, 27 men) and 113 high-tolerance subjects (42 women, 71 men), with a between-group sex-distribution difference at *P* = 0.05 [4]. Our model contains no sex-specific parameters; baseline values and sampling ranges represent pooled adult physiology, so the virtual population carries no sex label. Because this work analyzed exclusively previously published, group-level human data without new human or animal experiments, institutional review board approval was not required.

## Results

### Baseline behavior and population tolerance

At rest, the nominal model produced a stroke volume of 73.0 mL, ejection fraction of 0.57, MAP of 99.4 mmHg, and cardiac output of 5.48 L · min^−1^, with all eleven baseline hemodynamic metrics falling within accepted physiological ranges (S1 Text §S6). During graded hemorrhage, heart rate lay within the corresponding ATLS class band at every tested level: 86.5 bpm at 10% blood loss, 104.4 bpm at 20%, 137.3 bpm at 35%, and 142.2 bpm at 45% (S1 Text, Fig S2).

Without tuning to pressure-dissociation targets, the model reproduced the hallmark hemodynamic signature of compensated shock: at 20% blood loss, pulse pressure narrowed by 31.8% while MAP fell by only 4.7%. Disabling the baroreflex led to circulatory arrest by 35% blood loss, whereas intact compensation preserved 31.3 mmHg of MAP at 20% loss and 74.3 mmHg at 30% loss (S1 Text §S6). By contrast, resting baseline values and ATLS heart rates represent internal calibration checks rather than independent validation.

Across the 512 virtual subjects exposed to the stepwise LBNP protocol, 446 reached decompensation and 66 completed all stages (right-censored at the −90 mmHg ceiling). Median CSI was 602.1 mmHg · min (interquartile range 421.8–1,052.7; IQR ratio 2.50), with decompensation spanning −20 to −90 mmHg. This median sits within one standard deviation of the published human mean of 975 *±* 402 mmHg · min [23], although that absolute comparison is approximate because absolute CSI scales directly with protocol stage duration whereas tolerance ratios are duration-invariant (Simulated LBNP protocol).

Dividing the virtual population at the 32nd percentile of tolerance to mirror the human low-tolerance fraction [3] yielded 110 low-tolerance (21.5%) and 402 high-tolerance subjects because 68 subjects tied at the quantized 32nd-percentile value. The two groups withstood mean maximum suctions of −45.5 and −77.1 mmHg—straddling the empirical −60 mmHg human boundary without using it for classification—and differed most prominently in total blood volume (group-mean separation, 541 mL). All four baroreflex gains were modestly higher in the high-tolerance group (3.6–5.9%), a descriptive difference without an independent causal effect (Robustness to chronotropic dynamics, resting oscillations, and reference pressure).

### Volume state dominates under independent sampling

Across the 512-subject virtual population, blood volume correlated strongly with CSI (Spearman *ρ* = 0.87), whereas sympathetic chronotropic gain was essentially uncorrelated with tolerance (*ρ* = −0.002; Fig 1c), mirroring the human observation that resting sympathetic baroreflex sensitivity does not separate tolerance groups [2]. Scoring tolerance by raw decompensation beat yielded identical rank correlation (*ρ* = −0.0016) and nearly identical Sobol parameter rankings (Spearman *ρ* = 0.989; S1 Text §S9).

**Fig 1.**
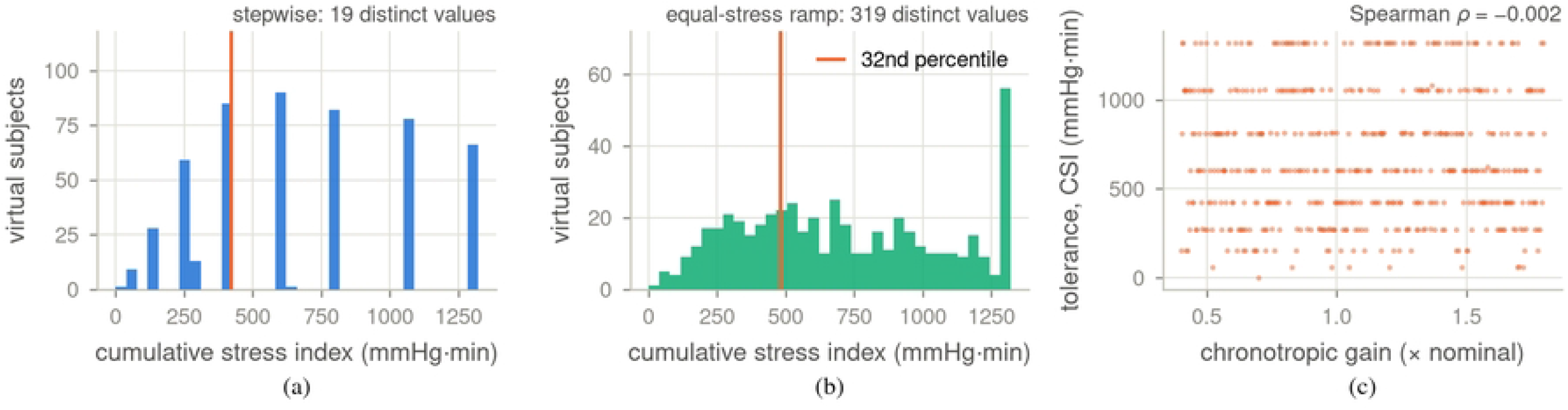
Tolerance across 512 virtual subjects under LBNP. (a) Distribution of cumulative stress index (CSI) under the stepwise protocol, showing the 32nd-percentile cut defining the low-tolerance group. (b) The same population under an equal-stress continuous ramp, resolving 319 distinct CSI values; the rightmost bar shows the 51 completers (fewer than the 66 stepwise completers because the matched linear ramp reaches −95 mmHg at beat 860 vs. −90 mmHg stepwise). (c) CSI versus chronotropic baroreflex gain, showing a near-zero Spearman correlation across the full sampled range.

In the primary Sobol decomposition (*N* = 8,192), blood volume (*S*_*T*_ = 0.807) and unstressed venous volume (*S*_*T*_ = 0.166) exceeded every other input by an order of magnitude (Table 3, Fig 2). Evaluated directly as groups, volume state led the sympathetic baroreflex group 0.938 to 0.082, giving a headline ratio of Λ = 11.48 (95% CI [11.00, 12.03]). Summing individual indices across the eight reflex parameters instead gives 0.136—a 66% inflation caused by double-counting internal reflex interactions. On the *N* = 512 design used across robustness tests, Λ = 12.28 ([10.31, 14.78]), bracketing the *N* = 8,192 headline (Table 4).

**Table 3.** Total-order Sobol indices for tolerance at the primary design (*N* = 8,192). Group indices are estimated directly via Eq (11) rather than summed from members. All thirteen individual parameters appear in Fig 2a.

| Parameter or group | *S<sub>T</sub>* (95 % CI) |
|---|---|
| Blood volume | 0.807 [0.786, 0.828] |
| Unstressed venous volume | 0.166 [0.160, 0.172] |
| Chronotropic gain | 0.004 [0.003, 0.004] |
| Volume-state group | 0.938 [0.916, 0.960] |
| member sum (two parameters) | 0.973 [0.952, 0.996] |
| Baroreflex group | 0.082 [0.079, 0.085] |
| member sum (eight parameters) | 0.136 [0.131, 0.141] |
| Other subject properties | 0.029 [0.028, 0.031] |

**Table 4.** Volume-to-reflex ratio Λ across the primary and robustness designs. Primary indices use *N* = 8,192; all robustness designs use *N* = 512 with the direct group estimator and joint bootstrap (*B* = 2,000). Coupled-volume designs are tabulated separately in Table 5; full nine-cell grids appear in Fig 3 and S1 Text §S9.

| Design | *N* | Λ (95 % CI) |
|---|---|---|
| Primary (headline) | 8,192 | 11.48 [11.00, 12.03] |
| Default reference | 512 | 12.28 [10.31, 14.78] |
| Adversarial range-grid cell (±300 mL, 0.4–1.8×) | 512 | 2.44 [2.07, 2.88] |
| Widest range-grid cell (±900 mL, 0.8–1.25×) | 512 | 31.85 [26.25, 39.50] |
| Slower relaxation, *k* = 0.10 (zero oscillations; ATLS intact) | 512 | 15.23 [12.90, 18.16] |
| Chronotropic gain × 0.25 | 512 | 11.18 [9.46, 13.31] |
| Chronotropic ablation | 512 | 10.00 [8.42, 11.86] |
| Per-subject reference MAP | 512 | 19.73 [16.12, 23.99] |
| Per-subject *κ* ∈ [16.7, 25] mL·mmHg<sup>−1</sup> (14th input) | 512 | 11.10 [9.24, 13.35] |
| Higher venoconstrictor reserve, *A*<sub>veno</sub> = 0.25 | 512 | 6.85 [5.73, 8.23] |
| Higher venoconstrictor reserve, *A*<sub>veno</sub> = 0.30 | 512 | 4.59 [3.82, 5.53] |
| Extended uncensored protocol (to −150 mmHg; 0 completers) | 512 | 10.83 [9.00, 13.14] |
| Continuous equal-stress ramp | 512 | 14.82 [12.47, 17.72] |
| Unstressed venous volume fixed (2,400 mL) | 512 | 9.00 [7.62, 10.57] |
| *κ* = 13.5 mL·mmHg<sup>−1</sup> | 512 | 7.53 [6.10, 9.36] |
| *κ* = 16.7 mL·mmHg<sup>−1</sup> | 512 | 12.13 [10.01, 14.82] |
| *κ* = 25.0 mL·mmHg<sup>−1</sup> | 512 | 9.68 [8.10, 11.60] |
| Maximum suction as outcome | 512 | 12.31 [10.39, 14.59] |

**Fig 2.**
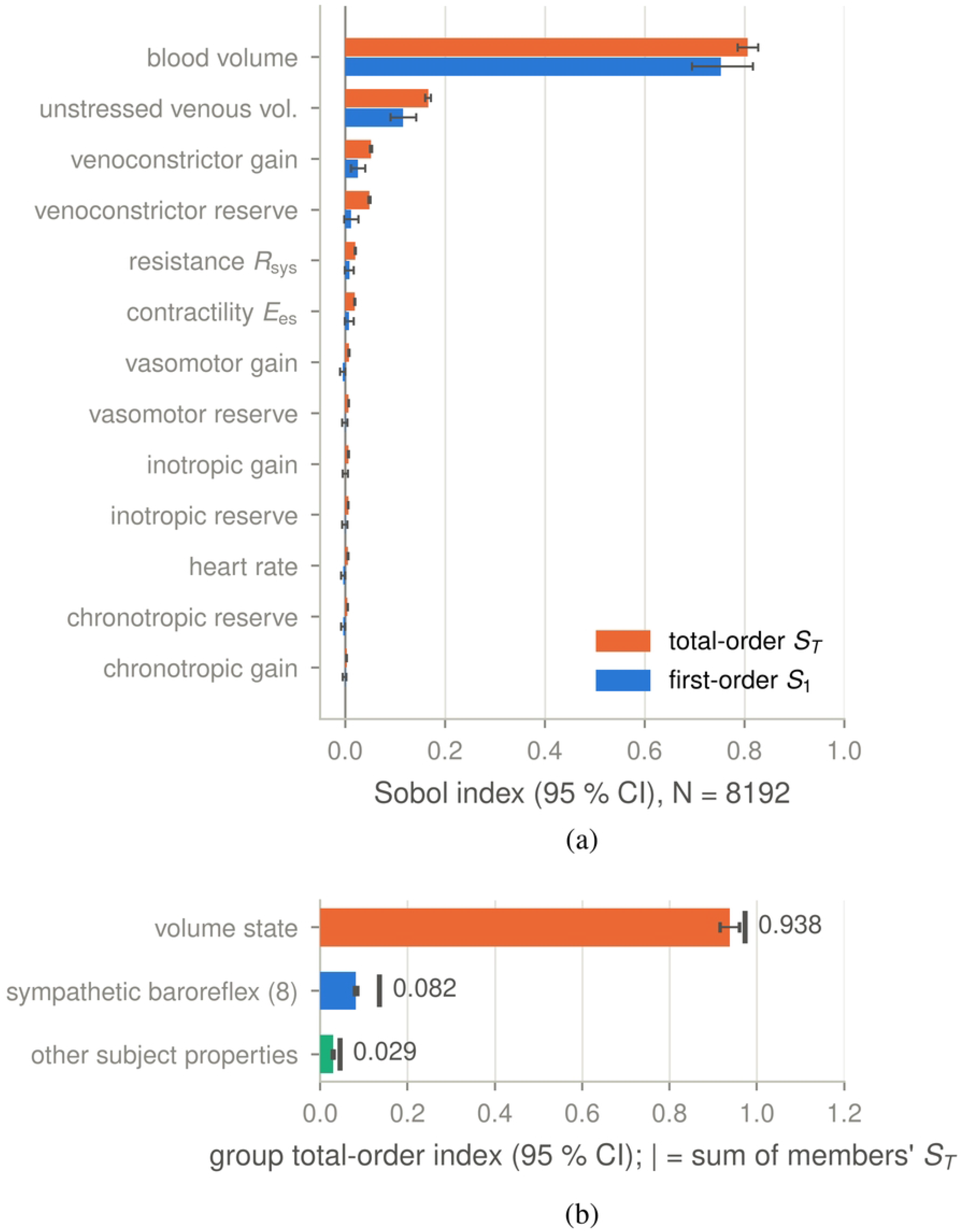
Sobol sensitivity indices for tolerance at the primary design (*N* = 8,192). Error bars denote 95% bootstrap confidence intervals (*B* = 2,000). (a) First-order (*S*_1_) and total-order (*S*_*T*_ ) indices for all thirteen sampled properties. (b) Direct group total-order indices; vertical markers indicate the sum of each group’s individual member indices, which the true group index cannot exceed. All three groups sit below their member sums at this sample size.

Individual total-order indices summed to 1.154 at *N* = 8,192 (and 1.144 at *N* = 512), indicating genuine multi-parameter interactions rather than sampling noise; direct group indices summed to 1.049, isolating between-group interaction. First-order estimates served purely as diagnostics: six of thirteen were slightly negative at *N* = 8,192 (all |*S*_1_| *<* 0.005, none excluding zero), as expected for near-zero indices (S1 Text §S11). Blood volume acted overwhelmingly through its main effect (*S*_1_ = 0.75 vs. *S*_*T*_ = 0.81). Within the reflex group, venoconstrictor gain and reserve carried almost all of the variance, yet even these remained an order of magnitude below the two volume parameters. Notably, the grouping does not favor volume by parameter count: the reflex group contains four times as many parameters.

### Sensitivity to sampling ranges, volume–capacity coupling, and protocol structure

Because Sobol magnitudes depend on assigned input widths, we evaluated the nine-cell joint grid spanning blood-volume half-widths of *±*300 to *±*900 mL and reserve ranges from 0.8–1.25*×* to 0.4–1.8*×* at *N* = 512 per cell (Fig 3). Volume state led the reflex group in every cell, with Λ spanning thirteenfold from 2.44 to 31.85 and every joint-bootstrap 95% interval excluding parity (lowest lower bound, 2.07). At the most adversarial corner ( *±*300 mL, 0.4–1.8*×* ), group indices were 0.760 ([0.680, 0.847]) for volume state and 0.311 ([0.275, 0.353]) for the reflex group (Λ = 2.44 [2.07, 2.88]). Reassuringly, the widest reserve column (0.4–1.8 *×*) corresponds to a chronotropic reserve standard deviation of 36% of resting heart rate, which lies squarely inside the human cohort dispersion rebuilt below (30–46%; Contribution of measured baroreflex reserve), and volume state led across all three cells of that column (Λ = 2.44–13.26).

**Fig 3.**
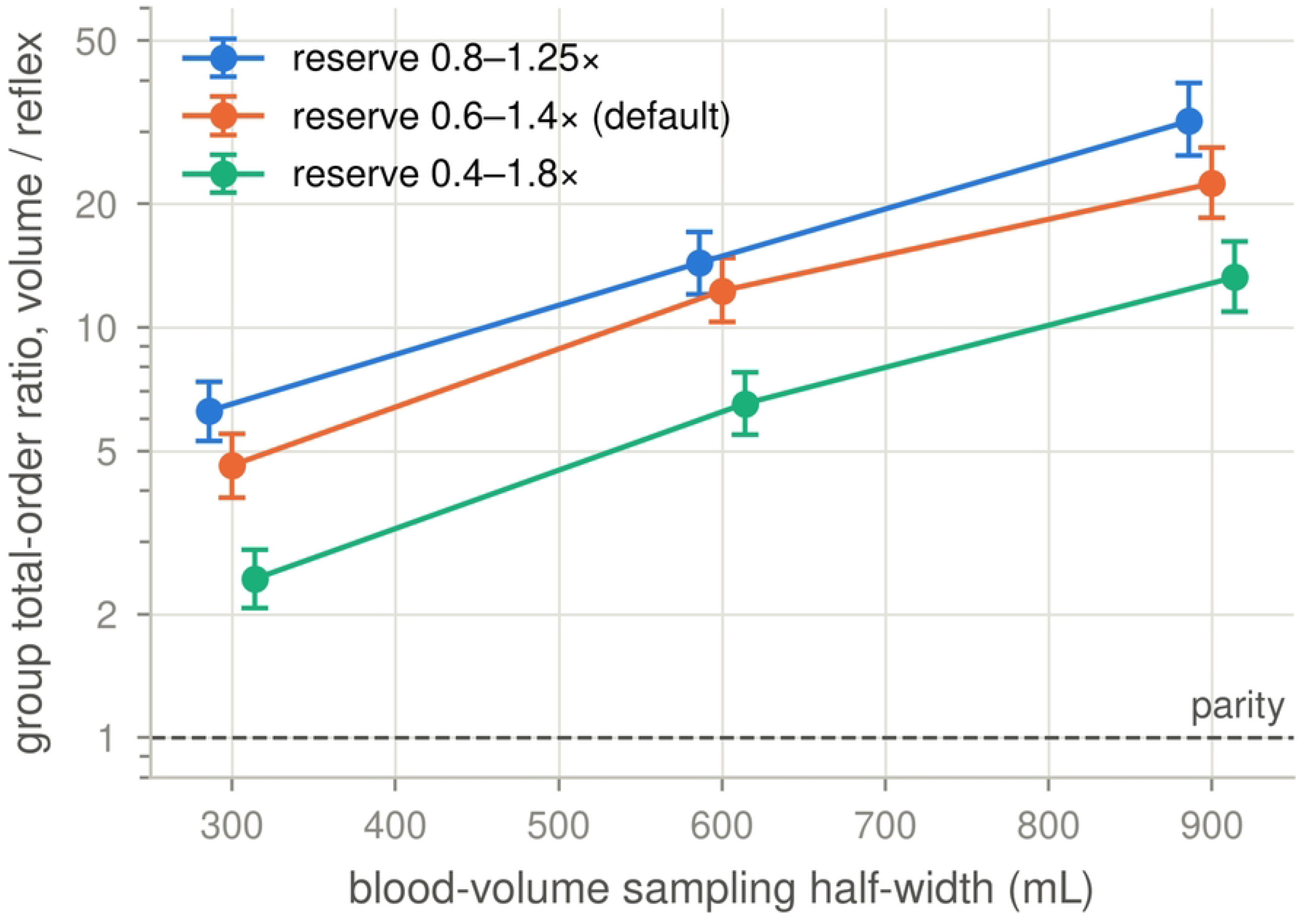
Volume-to-reflex ratio Λ across the joint grid of blood-volume and baroreflex-reserve sampling ranges (*N* = 512 per cell). Error bars are 95% joint-bootstrap confidence intervals (*B* = 2,000). Intervals widen with the blood-volume range, where Λ is largest. Dashed line denotes parity (Λ = 1).

In the primary design, however, blood volume and *V*_ven,un_ are sampled independently, routing the entire blood-volume spread directly into resting stressed volume. Coupling blood volume to venous capacity reveals a clear regime boundary (Table 5). When the unstressed reservoir scales proportionally with blood volume (while retaining its sampled variation), volume state still leads (Λ = 4.85 [4.04, 5.81]). When all extra blood is assigned to the unstressed reservoir and subjects differ only by a resting stressed-volume mismatch *m*, Λ crosses parity between *±*10% and *±*20% of the nominal 1,200 mL venous stressed volume (roughly *±*150–200 mL): volume state leads at *±*50% (Λ = 8.03), *±*30% (3.04), and *±*20% (1.54), whereas the sympathetic reflex group leads at *±*10% (0.61) and *±*5% (0.45). Pinning recruitable venoconstrictor volume so it cannot scale with reservoir size preserves the flip (Λ = 0.71 at *±*10%; 0.32 at *±*5%). Notably, coupling barely narrowed controllers-off resting MAP dispersion (5th–95th percentile 71.5–122.0 mmHg at *±*5% mismatch vs. 66.5–125.9 mmHg in the primary design), demonstrating that resting MAP spread is driven primarily by independently sampled *R*_sys,0_, *E*_es,0_, and HR_0_ rather than blood volume. Volume dominance in this model is therefore conditional on between-subject variation in resting stressed volume exceeding roughly *±*15% (S1 Text §S9).

**Table 5.** Effect of coupling blood volume to unstressed venous capacity (*N* = 512, direct group estimator). Mismatch *m* is a percentage of the nominal 1,200 mL resting venous stressed volume. In pinned runs, recruitable venoconstrictor volume is fixed to *A*_veno_ *a*_veno_ *×* 2,400 mL.

| Sampling structure | *V*<sub>ven,un</sub> formulation | Λ (95 % CI) | *S*<sub>*T*</sub><sup>vol</sup> / *S*<sub>*T*</sub><sup>ref</sup> / *S*<sub>*T*</sub><sup>other</sup> |
|---|---|---|---|
| Default (independent) | 2,100–2,700 mL, independent of BV | 12.28 [10.31, 14.78] | 0.965 / 0.079 / 0.030 |
| Proportional scaling | sampled +(2,400/4,562.5) ΔBV | 4.85 [4.04, 5.81] | 0.869 / 0.179 / 0.063 |
| Full coupling, ±50 % (±600 mL) | 2,400 + ΔBV + *m* | 8.03 [6.85, 9.44] | 0.903 / 0.113 / 0.045 |
| Full coupling, ±30 % (±360 mL) | 2,400 + ΔBV + *m* | 3.04 [2.58, 3.57] | 0.815 / 0.268 / 0.088 |
| Full coupling, ±20 % (±240 mL) | 2,400 + ΔBV + *m* | 1.54 [1.31, 1.81] | 0.636 / 0.413 / 0.146 |
| Full coupling, ±10 % (±120 mL) | 2,400 + ΔBV + *m* | 0.61 [0.52, 0.72] | 0.428 / 0.702 / 0.212 |
| Full coupling, ±5 % (±60 mL) | 2,400 + ΔBV + *m* | 0.45 [0.38, 0.53] | 0.369 / 0.820 / 0.263 |
| Full coupling, ±10 %, pinned | 2,400 + ΔBV + *m* (pinned) | 0.71 [0.61, 0.83] | 0.421 / 0.594 / 0.222 |
| Full coupling, ±5 %, pinned | 2,400 + ΔBV + *m* (pinned) | 0.32 [0.26, 0.39] | 0.274 / 0.856 / 0.332 |

Three additional structural checks under independent volume sampling confirmed the stability of the hierarchy (Table 4):

- **Per-subject pooling variability:** Sampling *κ* across 16.7–25 mL · mmHg^−1^ as a 14th property yielded Λ = 11.10 ([9.24, 13.35]). Pooling variability emerged as the second-largest determinant (*S*_*T*_ = 0.169 [0.146, 0.195]), behind volume state (0.798 [0.719, 0.886]; blood volume 0.676, *V*_ven,un_ 0.160) and more than double the entire reflex group (0.072 [0.061, 0.085]; venoconstrictor gain 0.043, reserve 0.040).
- **Higher venoconstrictor ceiling:** Raising nominal *A*_veno_ from 0.18 (432 mL) to 0.25 (600 mL) and 0.30 (720 mL) increased the reflex group index to 0.131 and 0.191, narrowing Λ to 6.85 ([5.73, 8.23]) and 4.59 ([3.82, 5.53]) while preserving volume dominance.
- **Right-censoring and outcome resolution:** Extending the stepwise protocol to −150 mmHg eliminated all completers (0 of 512; 95th percentile maximum suction −100 mmHg) and shifted Λ modestly from 12.28 to 10.83 ([9.00, 13.14]; volume 0.924, reflex 0.085). Under the equal-stress continuous ramp, distinct CSI values jumped from 19 to 319 (Fig 1b), subject ordering matched stepwise closely (Spearman *ρ* = 0.985), Λ strengthened to 14.82 ([12.47, 17.72]), and summed individual *S*_*T*_ fell from 1.144 to 1.014, indicating that part of the apparent stepwise interaction stemmed from outcome quantization. Maximum suction gave Λ = 12.31 ([10.39, 14.59]), and fixing *V*_ven,un_ at 2,400 mL gave Λ = 9.00 ([7.62, 10.57]; widening its range only raised Λ, S1 Text §S12).

### Robustness to chronotropic dynamics, resting oscillations, and reference pressure

The near-zero influence of chronotropic gain was neither an artifact of effector saturation nor a consequence of resting limit cycles. Complete chronotropic ablation, a fivefold higher reserve ceiling, and a 16-fold gain sweep each moved median CSI by ≤0.2%. Reducing nominal chronotropic gain up to 32-fold lowered median saturation depth at decompensation from 0.972 to 0.072, moving the operating point well below the saturation knee, yet Spearman *ρ* between gain and CSI remained within 0.015 of zero at every setting—more than twentyfold below the 0.325 threshold detectable at *P <* 0.05 in the 37-subject human comparison study [2] (S1 Text, Fig S1, §S9).

Resting limit cycles (151 of 512 subjects; 29.5%) arise from the discrete one-beat feedback lag at high chronotropic loop gain. Although chronotropic gain correlated weakly with CSI within both oscillating and stable strata (*ρ* ≈ −0.15), partial rank correlations controlling for the other twelve parameters stayed between −0.050 and −0.008 (S1 Text §S8). Critically, reducing the per-beat relaxation rate to *k* = 0.10 eliminated resting oscillations in 100% of subjects while keeping all four ATLS hemorrhage heart-rate classes within band (86.6, 104.8, 138.2, and 142.3 bpm) and increasing Λ to 15.23 ([12.90, 18.16]; Table 4). By contrast, reducing nominal chronotropic gain fourfold (*G*_chrono_*/*4) also removed oscillations (Λ = 11.18 [9.46, 13.31]), but pushed ATLS classes II and III out of band (88.6 and 113.2 bpm) and desaturated the effector. Complete chronotropic ablation yielded Λ = 10.00 ([8.42, 11.86]). Thus, the resting oscillations are a discrete-time controller artifact whose elimination via *k* = 0.10 strengthens rather than weakens volume dominance.

Assigning each subject its own controllers-off baseline MAP as *P*_ref_ removed resting reflex pre-engagement and increased Λ from 12.28 to 19.73 ([16.12, 23.99]), as the reflex group index dropped from 0.079 to 0.043 and variance shifted to *R*_sys,0_ and *E*_es,0_ (S1 Text §S7). Across the full *N* = 512 nine-cell sampling-range grid under per-subject *P*_ref_, Λ spanned 4.08 to 52.38, excluding parity in every cell (lowest 95% lower bound, 3.37; S1 Text §S9). Retaining the shared set-point in the primary analysis is therefore conservative.

### Contribution of measured baroreflex reserve

Human high-tolerance subjects exhibit larger chronotropic and vasoconstrictor reserves during LBNP than low-tolerance subjects [4]. To quantify how much of the human tolerance contrast these reserves explain, we constructed matched virtual pairs differing in one or both reserve parameters, with all other sampled properties set to the midpoints of Table 2.

Measured chronotropic reserve above resting heart rate was 63.2% in low-tolerance and 103.1% in high-tolerance subjects, and vasoconstrictor reserve above resting total peripheral resistance was 51.9% and 73.9%, corresponding to model multipliers of 0.703 versus 1.146 (chronotropic) and 0.741 versus 1.056 (vasoconstrictor), all within our sampled ranges. Note that the source reports high-tolerance maximum total peripheral resistance as 28 *±* 1 mmHg · min · L^−1^ in its abstract and 27 *±* 1 mmHg · min · L^−1^ in its results [4]; we adopted 28, which yields the larger vasoconstrictor contrast (using 27 would lower the high-tolerance multiplier from 1.056 to 0.967). Mapping the reported group mean presyncope times (971 *±* 25 s and 1,545 *±* 23 s) through the USAISR stage schedule yields reference CSI values of 521.0 and 1,160.0 mmHg · min, a contrast of 2.226. Because the time-to-CSI map is piecewise linear and convex, Jensen’s inequality implies that CSI at the mean time slightly understates mean CSI; evaluating expected CSI over normal time distributions matched to the reported means and standard deviations raises both groups (535.8 and 1,177.5 mmHg · min) and shifts the target ratio negligibly from 2.226 to 2.20 (S1 Text §S9).

Under the stepwise protocol with shared *P*_ref_, changing chronotropic reserve, vasoconstrictor reserve, or both produced a CSI ratio of 1.0035 (0.28% of the human excess above unity): the matched pair decompensated at beats 561 and 562 (CSI 602.1 vs. 604.2 mmHg · min, a single beat inside the −70 mmHg stage). Re-running on the USAISR schedule gave 1.0046 (0.38% of excess; beats 461 vs. 462; S1 Text §S3), and individualizing *P*_ref_ reduced both single-channel ratios to 1.0000 while leaving the combined ratio at 1.0035. On the continuous equal-stress ramp, where the endpoint is not quantized to stages, the channels separated cleanly: chronotropic reserve accounted for 0.7% of the human excess above unity, vasoconstrictor reserve for 1.5%, and both combined for 2.2% (against a ramp reflex group index of 0.064 [0.055, 0.074] vs. 0.951 [0.869, 1.038] for volume state).

Expressed continuously as the blood-volume offset needed for the low-reserve subject to match the high-reserve subject’s decompensation beat, the reserve differences were worth 43 mL (chronotropic), 27 mL (vasoconstrictor), and 55 mL (combined) under shared *P*_ref_, and 61 mL (combined) under per-subject *P*_ref_ —small relative to the 434 mL minimum benchmark derived in The scale of mechanism required.

Examining hemodynamics at beat 541 (81 beats into the −60 mmHg stage, just prior to decompensation at beats 561/562) reveals why reserve contributes so little (Fig 4). In the chronotropic pair, heart rate increased by 21.9% (111.0 to 135.4 bpm), but stroke volume fell by 15.3%, so cardiac output rose by only 3.3% (1.219 *×* 0.847 ≈ 1.03) and MAP rose by 1.4%. In the vasoconstrictor pair, systemic resistance rose by 6.8% while stroke volume fell by 4.8%, lowering cardiac output by 5.5% and shifting MAP by only 0.9%.

**Fig 4.**
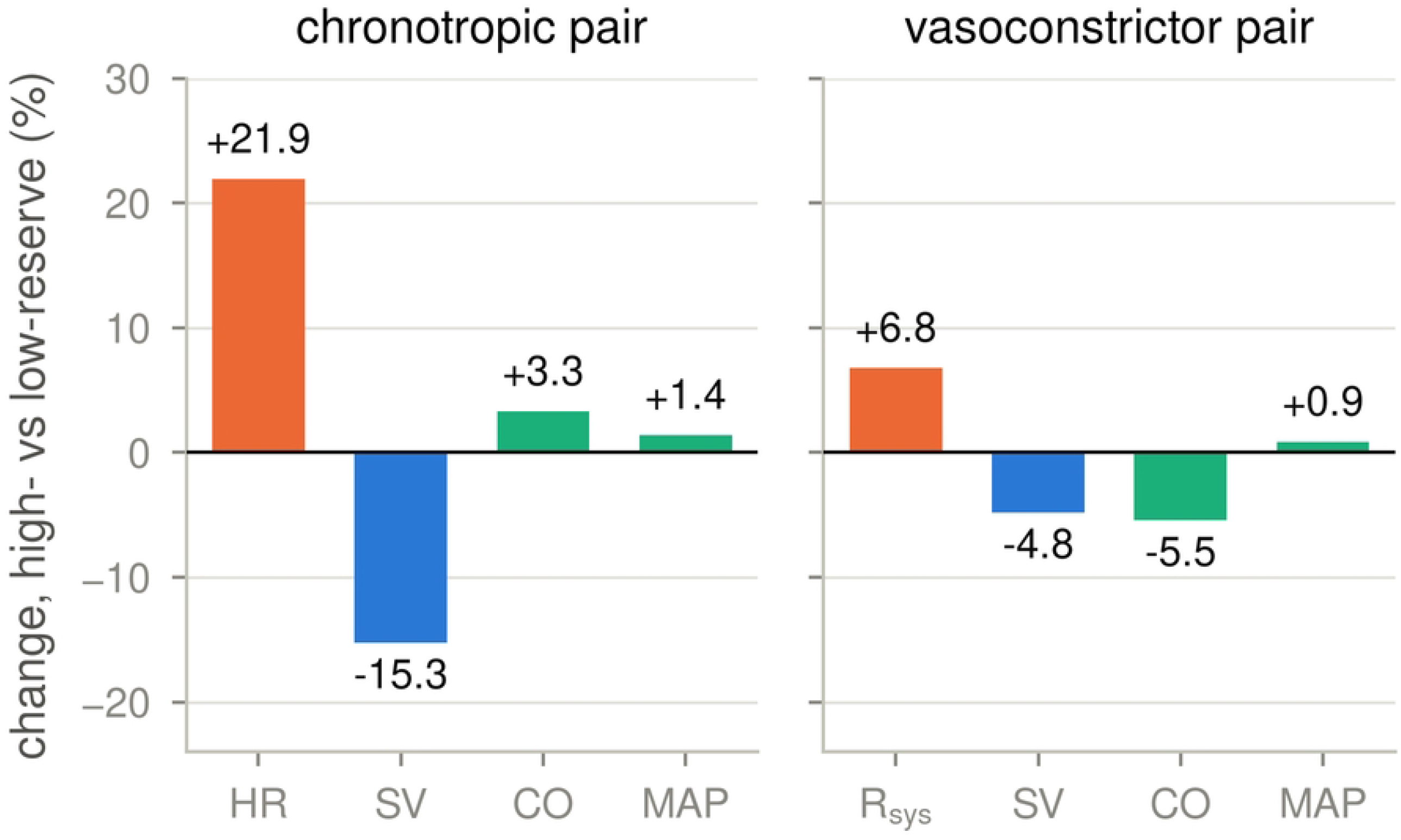
Hemodynamic cancellation near decompensation. Percentage change in the high-reserve subject relative to the low-reserve subject at beat 541 (within the −60 mmHg stage) for the chronotropic and vasoconstrictor matched pairs. Each effector responds in the expected direction, but downstream stroke-volume and flow adjustments largely cancel the net effect on cardiac output and mean arterial pressure.

In the reference matched pair, the high-reserve subject’s chronotropic gain–reserve multiplier product (*g*_chrono_*a*_chrono_ = 1.1 *×* 1.146 = 1.26) placed it in a mild resting limit cycle (MAP peak-to-peak 2.29 mmHg over the final 20 baseline beats; low-reserve subject steady at 0.0004 mmHg), although both subjects were completely steady (MAP peak-to-peak less than 0.005 mmHg) throughout the 20 beats preceding beat 541. Re-running the matched pair with the oscillation-free relaxation *k* = 0.10 eliminated resting oscillations in both subjects (0.00 mmHg) and left the comparison otherwise untouched: beat-541 shifts of +21.9% heart rate, −15.3% stroke volume and +3.3% cardiac output for the chronotropic pair, and +21.3%, −19.5% and −2.4% for the combined pair, every channel within 0.002 percentage points of the reference run; the same decompensation beats (561 vs. 562); and nearly identical blood-volume equivalents (61 mL chronotropic; 66 mL combined; S1 Text §S9). (Dividing *G*_chrono_ by four instead reduced the beat-541 heart-rate rise to +11.6% due to effector desaturation, still yielding −8.0% stroke volume and +2.7% cardiac output with same-beat decompensation.)

Finally, we tested whether the observed human reserve differences could arise purely through linear correlation (*r*) with blood volume, without any direct causal effect of reserve. Groups separated by *d* standard deviations in blood volume would differ in a correlated reserve by *r d* standard deviations. Rebuilding the human cohort’s reserve standard deviations via the delta method from the reported group means, standard errors, and sample sizes in [4]—bracketing the unreported within-subject resting-to-maximal correlation *ρ* over 0–0.7—yields human gaps of 0.87–1.34 standard deviations for chronotropic reserve (cohort SD 30–46% of resting heart rate) and 0.29–0.49 for vasoconstrictor reserve (cohort SD 45–75% of resting resistance; S1 Text §S9). At the modeled groups’ blood-volume separation (*d* = 1.56), reproducing these gaps through confounding alone requires *r* = 0.55–0.85 for chronotropic reserve and *r* = 0.19–0.32 for vasoconstrictor reserve. Because blood volume was not measured in [4], *d* = 1.56 is a model-derived value; if true human blood-volume separation were smaller, required *r* would scale inversely, exceeding unity for chronotropic reserve at high *ρ* whenever *d* falls below roughly 1.3 standard deviations (S1 Text §S9).

## Discussion

### Effective stressed volume as a conditional determinant

Under independent sampling of subject properties, volume state dominates modeled LBNP tolerance by an order of magnitude (Λ = 11.48 at *N* = 8,192), leading the eight modeled sympathetic baroreflex parameters across every tested sampling-range combination (Λ = 2.44–31.85), across per-subject pooling variability (Λ = 11.10), across higher physiological venoconstrictor ceilings (*A*_veno_ = 0.25–0.30, Λ = 4.59–6.85), under an extended uncensored protocol (Λ = 10.83), and under oscillation-free controller relaxation (*k* = 0.10, Λ = 15.23). Chronotropic baroreflex gain exerts negligible leverage (*S*_*T*_ = 0.004), aligning with human evidence that resting sympathetic baroreflex sensitivity does not distinguish tolerance phenotypes [2]. Notably, when *κ* varies across subjects over the physiological range [22], individual pooling susceptibility ranks second (*S*_*T*_ = 0.169), ahead of all eight baroreflex parameters combined (*S*_*T*_ = 0.072).

Crucially, however, our volume–capacity coupling sweep demonstrates that this hierarchy is governed by **resting stressed volume**, not raw total blood volume. When extra blood is absorbed by a correspondingly larger unstressed venous reservoir, volume state dominates only when between-subject stressed-volume mismatch exceeds roughly *±*15% of nominal (*±* 150–200 mL)—the physical scale that matches the *±*173 mL recruitment half-width of the nominal venoconstrictor reserve (259–605 mL). Below *±*10% stressed-volume mismatch, the sympathetic reflex group overtakes volume state (Λ = 0.45–0.61). Part of the ordering also reflects model structure: Eq (8) injects LBNP sequestration directly into effective unstressed venous volume, the exact state variable controlled by blood volume, *V*_ven,un_, and venoconstriction.

This conditional regime boundary reconciles the model with human orthostatic physiology. Within individuals, acute manipulations of effective circulating volume shift tolerance substantially: plasma volume correlates strongly with orthostatic tolerance across volunteers and patients with unexplained syncope [30], acute volume expansion completely restores LBNP tolerance during whole-body heat stress [31], and withdrawing an average of 511 mL of blood from men to match women’s blood volume and oxygen-carrying capacity eliminates the sex gap in LBNP tolerance [32]. Between individuals, however, larger absolute blood volume does not guarantee superior tolerance when vascular capacitance and cardiac compliance co-adapt: endurance-trained athletes carry 10–20% more blood volume yet can display reduced or unchanged LBNP tolerance due to higher left ventricular diastolic compliance and a steeper Frank–Starling relation [33], and larger absolute blood volume in men accompanies larger body size and vascular capacity [4]. The coupled-volume crossover mirrors this distinction: blood volume drives modeled tolerance only insofar as it changes effective stressed volume relative to vascular capacity.

### Venous-return limitation of baroreflex reserve

Setting chronotropic and vasoconstrictor reserves to measured human group values shifted modeled tolerance by only one beat under stepwise LBNP and by 2.2% of the human excess above unity on the continuous ramp, equivalent to 55 mL of circulating blood volume (66 mL at *k* = 0.10). This quantifies the modeled ceiling on sympathetic reserve; it does not imply that autonomic reflexes are physiologically inert.

The hemodynamic breakdown at beat 541 explains why reserve saturates in effect. Raising heart rate by 21.9% reduced stroke volume by 15.3%, leaving cardiac output just 3.3% higher. Truncated ventricular filling does not explain this fall: with the exponential EDPVR and *R*_mitral_ = 0.005 mmHg·s·mL^−1^, the filling time constant is ≈ 0.02 s at rest and ≈ 0.1 s near decompensation, so shortening diastole from 0.35 s to 0.28 s lowers filling equilibrium by only ∼ 3%, roughly one fifth of the stroke-volume drop. Directly reducing *R*_mitral_ tenfold (making filling nearly instantaneous) left the stroke-volume fall unchanged ( −15.4% vs. − 15.3%) and nudged the cardiac-output gain only from 3.3% to 4.6% (and to 1.6–2.2% at 2–5*×* nominal resistance; S1 Text §S9). One caveat accompanies this check: because *e*(*τ* ) scales systole and diastole proportionally with cycle length *T*, whereas human systolic duration shortens less steeply than diastole during tachycardia [10, 20], diastolic filling-time truncation could play a larger role in vivo than in this model.

Instead, near-conservation of cardiac output reflects venous-return limitation. At beat 541 (within the −60 mmHg stage), Eq (8) pools 1,200 mL into the effective unstressed reservoir, matching the entire nominal resting venous stressed volume (1,200 mL) and leaving filling sustained almost entirely by venoconstrictor recruitment (nominal ceiling 432 mL). Beat-mean venous pressure had fallen from 8.2 mmHg at rest to 1.8–1.9 mmHg in both subjects. Because venous return per minute is nearly fixed, beating faster merely divides that inflow into smaller strokes. Human recordings show a directionally similar signature, with higher heart rate and smaller stroke volume but no significant difference in cardiac output among high-tolerance individuals with preserved baroreflex engagement [6].

The small modeled effect of arteriolar vasoconstrictor reserve (27 mL equivalent, with cardiac output falling 5.5%) is also partly structural. Because the systemic venous bed is lumped into a single compartment, the model lacks parallel high-compliance (splanchnic) and low-compliance (extrasplanchnic) venous pathways and cannot represent flow-redistribution augmentation of venous return (the DeJager–Krogh mechanism) [27, 34, 35]. In vivo, selective splanchnic arteriolar constriction lowers downstream venous distending pressure and passively translocates blood from the splanchnic reservoir into the central circulation, whereas elevating global *R*_sys_ in a single-compartment venous model impedes venous inflow without redistributing stressed volume.

Confounding by blood volume adds a further interpretive constraint. On human cohort standard deviations (Contribution of measured baroreflex reserve), a correlation of *r* = 0.19–0.32 for vasoconstrictor reserve or *r* = 0.55–0.85 for chronotropic reserve would reproduce the human reserve differences at the modeled blood-volume separation (*d* = 1.56) without any direct causal effect of reserve. Although the chronotropic requirement exceeds unity if true human blood-volume separation falls below ∼ 1.3 standard deviations, confounding cannot be ruled out for either channel from group-level reserve differences alone; measuring blood volume and reserve in the same volunteers is required to separate them. Similarly, sudden bradycardia precedes presyncope at comparable intervals in both human groups (48 *±* 6 s vs. 56 *±* 6 s) yet is implicated in terminating tolerance [4]; because our model lacks a vasovagal withdrawal pathway, it cannot evaluate how neurogenic bradycardia interacts with volume depletion.

### The scale of mechanism required

Four physiological mechanisms omitted from this model could contribute to human tolerance differences: cardiopulmonary afferent reflexes, pulmonary blood-volume mobilization, transcapillary fluid exchange, and cerebral autoregulation. Because the first three act largely by altering effective cardiac preload, the model’s tolerance–volume curve supplies a quantitative benchmark: the effective-preload difference needed to reproduce the 2.23-fold human tolerance ratio (2.20 after accounting for Jensen’s inequality).

Inverting the model’s tolerance–volume curve directly yields a minimum effective-preload requirement of 434 mL under the USAISR schedule (440 mL under the model’s staging, reaching a ratio of 2.19 at the protocol ceiling), rising to 484 mL under a log-linear population fit and 805 mL under a linear fit (while the modeled group-mean contrast is 785 mL; S1 Text §S9). This spans 9.5–17.6% of nominal baseline blood volume (4.56 L), with the spread reflecting how the staircase-like volume–CSI relation is inverted.

LBNP engages both arterial and cardiopulmonary baroreceptors [22]. In multi-compartment models, cardiopulmonary afferents modulate venous unstressed volume and arteriolar resistance [15]—downstream pathways represented here, though without independent low-pressure sensing or afferent dynamics that could shift the timing and gain of compensation.

Regarding the pulmonary reservoir, comparable models assign roughly 9% of total blood volume (≈ 410 mL at our baseline) to the pulmonary circulation [15]. In a static-reservoir check under the USAISR schedule, adding 410 mL of effective preload raises median tolerance by a factor of 1.99 (2.00 in the nominal subject, with 25% of virtual subjects reaching 2.226), whereas mobilizing half (205 mL) yields a median ratio of 1.46 (under the model’s own staging, medians are 1.75 and 1.35, with 9% reaching 2.226; S1 Text §S9). However, because both low- and high-tolerance humans unload the pulmonary bed during LBNP, only the *between-group difference* in pulmonary mobilization contributes to the tolerance gap; closing a 434 mL gap via the pulmonary bed alone would require near-complete differential unloading between otherwise matched subjects.

Transcapillary fluid exchange faces the same constraint. During a 10-min exposure at −70 to −75 mmHg LBNP, healthy adults lose 491 ± 29 mL of plasma volume via net capillary filtration [36]. Because LBNP drives net fluid *loss* out of the vasculature rather than refill, explaining a 434 mL contrast through transcapillary filtration alone would require high-tolerance individuals to lose almost no plasma while low-tolerance individuals lost nearly the full ∼491 mL. Both pulmonary unloading and differential filtration could contribute meaningfully alongside other factors, but neither plausibly accounts for the entire 434 mL benchmark in isolation. Finally, cerebral autoregulation acts on a distinct pathway: human presyncope is ultimately a cerebral-perfusion event, whereas our endpoint tracks systemic systolic pressure.

### Relation to prior models and clinical interpretation

Our independent-sampling hierarchy agrees qualitatively with Ursino’s single-subject hemorrhage perturbation analysis—where unstressed venous volume control led and heart-rate control had minimal leverage [10]—and with Pruett et al.’s virtual-population hemorrhage study identifying stressed blood volume as the dominant predictor of collapse [8]. Our work extends those findings by quantifying direct group total-order indices across a full staged LBNP protocol, exposing a thirteenfold sensitivity to sampling-range assumptions that fixed-range cardiovascular sensitivity analyses miss [11–13], identifying the *±*15% resting stressed-volume crossover under volume–capacity coupling, and testing the model quantitatively against human reserve measurements.

Clinically, these findings frame a testable hypothesis rather than an established diagnostic rule. If effective stressed volume strongly governs tolerance while sympathetic reflex responses are bounded by venous return, two trauma patients with identical estimated blood loss can display sharply different hemodynamic stability simply because their baseline effective volume states differ—a plausible contributor to the poor alignment between vital-sign classes and blood-loss categories [5]. This motivates investigating direct or surrogate markers of effective circulating volume alongside heart-rate and pressure trajectories, while recognizing that vagal control, vasovagal withdrawal, and individual pooling compliance also require empirical evaluation.

## Limitations

Our conclusions hold within the scope of this reduced-order architecture. First, every baroreflex effector is a monotone function of pressure error, precluding sympathetic withdrawal and sudden vasovagal bradycardia [4]; ranking volume state against neurogenic presyncope requires an explicit vasovagal reflex model. Second, the model is not sex-resolved, even though sex-specific LBNP hemodynamics have been modeled explicitly [9] and sex distributions differed between the human reference groups at *P* = 0.05 [4]. Third, fixed structural simplifications—including a single lumped venous bed without DeJager–Krogh redistribution, proportional systolic timing, and fixed mitral resistance—restrict our ranking to relative influence within the modeled topology.

Protocol and sampling assumptions also bound the quantitative estimates. The systolic-pressure endpoint is a hemodynamic surrogate rather than cerebral presyncope, and instantaneous LBNP transfer quantizes the stepwise outcome to 19 values (mitigated, though not dynamically resolved, by the continuous ramp) while omitting transport delays; discrete one-beat feedback produces resting limit cycles at *k* = 0.35 that vanish at *k* = 0.10 without altering calibration or the ranking. Finally, the reconstructed human dispersion for vasoconstrictor reserve (45–75% of resting resistance) exceeds our widest tested range (SD 28%); although single-beat peak noise inflates the human estimate and arteriolar reserve carries low leverage here (*S*_*T*_ = 0.008), wider vasoconstrictor variation in a multi-bed circulation warrants future study.

## Conclusion

This study places circulating volume and sympathetic baroreflex control on a single scale and locates the boundary between them. Circulating volume state dominates modeled LBNP tolerance over the eight sympathetic baroreflex parameters whenever resting stressed volume varies by more than roughly *±*15% across individuals, whereas sympathetic reflexes—principally venoconstriction—lead when resting stressed volume is tightly coupled to vascular capacity within *±*10%. Neither determinant holds unconditionally, and the crossover between them is the result.

Independent of sampling assumptions, venous-return limitation restricts measured human chronotropic and vasoconstrictor reserve differences to the equivalent of just 55 mL of blood volume (66 mL without resting oscillations), far below the 434 mL minimum effective-preload contrast required to reproduce the observed 2.23-fold human tolerance difference. Reflex reserve of the magnitude reported in humans therefore cannot account for that difference on its own. Measuring circulating blood volume, vascular pooling, and autonomic reserve in the same cohort would test these boundaries directly, and the implementation and saved outputs provided here make that comparison straightforward to reproduce and extend.

## Supporting information

**S1 Text. Supplementary material**. Detailed documentation of baseline parameter provenance and calibration choices (S1), uniform sampling ranges (S2), the pooling coefficient sweep and USAISR stage schedule (S3), numerical verification of volume conservation, step convergence, and Sobol accuracy (S4), scoring verification (S5), resting baseline consistency and graded hemorrhage calibration (S6), shared versus per-subject reference pressure (S7), resting oscillations, stage-end settling, and stratified rank correlations (S8), robustness analyses including volume–capacity coupling, per-subject *κ, k* = 0.10 matched-pair stability, human-unit confounding, Jensen’s inequality check, mitral-resistance sweep, and effective-preload inversions (S9), complete experiment index (exp01–exp58, S10), Sobol convergence with sample size (S11), and the unstressed-venous-volume sweep (S12), together with Figs S1–S5.

**S2 File. Model code, experiment scripts, and saved results**. Complete JAX cardiovascular model, scripts reproducing every reported table and figure (exp01–exp58), saved numerical outputs, software environment specifications and a README. Supplied as S2_File.zip.

